# Targeted Degradation of IL6ST as a Novel Strategy for IL-6 Signalling Suppression by Human Cytomegalovirus

**DOI:** 10.64898/2026.12.07.771858

**Authors:** Xinyue Wang, Marisa Oliveira, Benjamin Ravenhill, Ceri A. Fielding, Robin Antrobus, Richard J. Stanton, Michael P. Weekes

## Abstract

Human cytomegalovirus downregulates hundreds of host proteins during infection, but the viral genes responsible and the functional consequences for many of these targets remain unknown. Here we identify the shared IL-6 family cytokine signal-transducing receptor IL6ST as a novel target of the previously uncharacterised HCMV protein US15. Proteomic analysis of HCMV block deletion mutants together with SILAC-based interactome analysis identified US15 as a high-confidence interactor of IL6ST. US15 was both necessary and sufficient for IL6ST downregulation, and Bafilomycin A1 treatment rescued both IL6ST and US15 protein levels, suggesting a model in which US15 promotes IL6ST’s acidification-dependent lysosomal degradation. Functionally, US15-mediated IL6ST downregulation impaired IL-6 trans-signalling. IL-6 induced STAT1/3 phosphorylation was significantly inhibited in the presence of US15, and the downstream transcriptional target SOCS3 was significantly reduced. Overall, these findings identify US15 as a novel viral cytokine-signalling antagonist and establish targeted degradation of the shared signal-transducing receptor IL6ST as a previously unrecognised mechanism by which HCMV modulates IL-6 family cytokine signalling.

**Author summary:** Human cytomegalovirus infects most people and remains in the body for life. Although it rarely causes illness in healthy individuals, it can cause severe disease in newborn babies and people with weakened immune systems. To survive for decades, the virus carries many genes whose job is to interfere with the body’s natural defences, but the functions of many of these genes are still unknown. In this study, we discovered the role of one such gene, called US15. We found that US15 targets an important cell surface receptor called IL6ST to the cell’s recycling system for destruction. IL6ST normally allows cells to respond to a family of immune messenger molecules that help coordinate antiviral defences. Without the receptor, infected cells become much less able to detect these warning signals. We also showed that removing US15 from the virus restores IL6ST and allows immune signalling to recover. Our work identifies the first known function of US15 and reveals a previously unknown strategy used by human cytomegalovirus to interfere with communication between cells during infection.

## Introduction

Human cytomegalovirus (HCMV) is a ubiquitous herpesvirus that establishes lifelong persistence in the host. While primary infection is generally subclinical, HCMV is a major cause of morbidity and mortality in immunocompromised individuals, including transplant recipients, and is the leading infectious cause of congenital birth defects [1–3]. HCMV has the largest genome of any characterised human virus (∼236 kbp), encoding ∼170 canonical protein-coding genes, of which only ∼45 are required for replication in vitro [1, 2]. Many of the remaining accessory genes modulate host-cell processes, including innate and adaptive immune defences, making HCMV a paradigm of viral immune evasion [4, 5]. Quantitative temporal proteomics has revealed that HCMV downregulates hundreds of host proteins during infection, many via proteasomal or lysosomal degradation [6, 7], yet the viral genes responsible and the functional consequences for the majority of these targets remain unknown.

IL-6 signalling plays a complex role during HCMV infection. HCMV modulates IL-6 production in a cell-type-dependent manner. Exposure to HCMV or its products induces IL-6 production in endothelial cells [8–10] and monocytic cells [11], while HCMV exposure enhances LPS-induced IL-6 production in macrophage cultures [12]. These responses may involve both infected cells and indirect, bystander-mediated effects. Conversely, productive HCMV infection suppresses IL-6 production in fibroblasts through post-transcriptional destabilisation of IL-6 mRNA [13], highlighting the complex and context-dependent regulation of this cytokine during infection. Together, these effects contribute to the altered inflammatory cytokine milieu associated with HCMV infection [14, 15]. The viral chemokine receptor US28 can enhance IL-6-STAT3 signalling through autocrine induction of IL-6 [16]. Conversely, IL-6 signalling has also been implicated in HCMV latency reversal, as inhibition of IL-6 activity impairs reactivation and reduces immediate-early gene expression [17]. Together, these findings suggest that HCMV has evolved to fine-tune, rather than simply inhibit, IL-6 signalling during infection.

IL-6 signals through two distinct mechanisms. Classical signalling occurs when IL-6 binds to the membrane-bound IL-6 receptor α (IL-6Rα) on cells that express this receptor, whereas trans-signalling is triggered when IL-6 complexes with a soluble form of IL-6Rα (sIL-6Rα) and activates cells that express only the signal-transducing subunit IL6ST (also known as gp130) [18]. IL6ST is the common signal-transducing receptor subunit used by most members of the IL-6 cytokine family including IL-11, leukemia inhibitory factor (LIF), oncostatin M (OSM), cardiotrophin-1 (CT-1), ciliary neurotrophic factor (CNTF) and cardiotrophin-like cytokine factor 1 (CLCF1) but with the exception of IL-31 [19]. Ligand binding induces receptor oligomerisation and activation of the JAK–STAT pathway, resulting in phosphorylation of STAT1 and STAT3 and induction of target genes including Suppressor Of Cytokine Signaling 3 (SOCS3) [20]. Since IL6ST is broadly expressed whereas membrane IL-6Rα expression is largely restricted to hepatocytes and selected immune cells, trans-signalling greatly expands the range of cells capable of responding to IL-6, including fibroblasts [21].

HCMV encodes multiple proteins that modulate JAK–STAT signalling downstream of cytokine receptors [22, 23]. For example, the immediate-early protein IE1 disrupts canonical IL-6 signalling by sequestering STAT3 in the nucleus, thereby inhibiting IL-6-induced STAT3 phosphorylation and *SOCS3* expression before redirecting signalling towards a STAT1-dominated, IFNγ-like transcriptional programme [22, 23]. Despite these effects on intracellular signalling, it remains largely unknown whether HCMV directly targets host cytokine receptors themselves. Our prior quantitative proteomic studies identified IL6ST as one of the few cytokine receptors consistently downregulated during HCMV infection [6], but the viral factor responsible and the biological significance of this downregulation have remained unknown.

We therefore sought to identify the viral gene responsible for IL6ST downregulation and to determine the functional consequences of IL6ST downregulation. Using quantitative proteomics, SILAC-based co-immunoprecipitation (SILAC co-IP), and functional assays of IL-6 trans-signalling, we demonstrate that US15 interacts with IL6ST, is both necessary and sufficient for its lysosomal degradation, and impairs downstream STAT1/3 phosphorylation and SOCS3 transcription. These results assign a function to US15 and identify the shared IL-6 family signal-transducing receptor IL6ST as a previously unrecognised target of HCMV immune evasion.

## Results

### IL6ST is downregulated during HCMV infection and interacts with HCMV US15

To identify components of the IL-6 signalling pathway that are targeted by HCMV, we compared proteins previously found to be downregulated during HCMV infection [6, 24] with a database of proteins involved in IL-6-mediated signalling [25]. Of 480 downregulated host proteins, three overlapped with IL-6 signalling components (Fig 1A). Among these, IL6ST (also known as gp130) was the only protein downregulated early during infection in both whole-cell lysate (WCL) and plasma membrane (PM) proteomic datasets [6, 7, 24] (Fig 1B).

**Fig 1.**
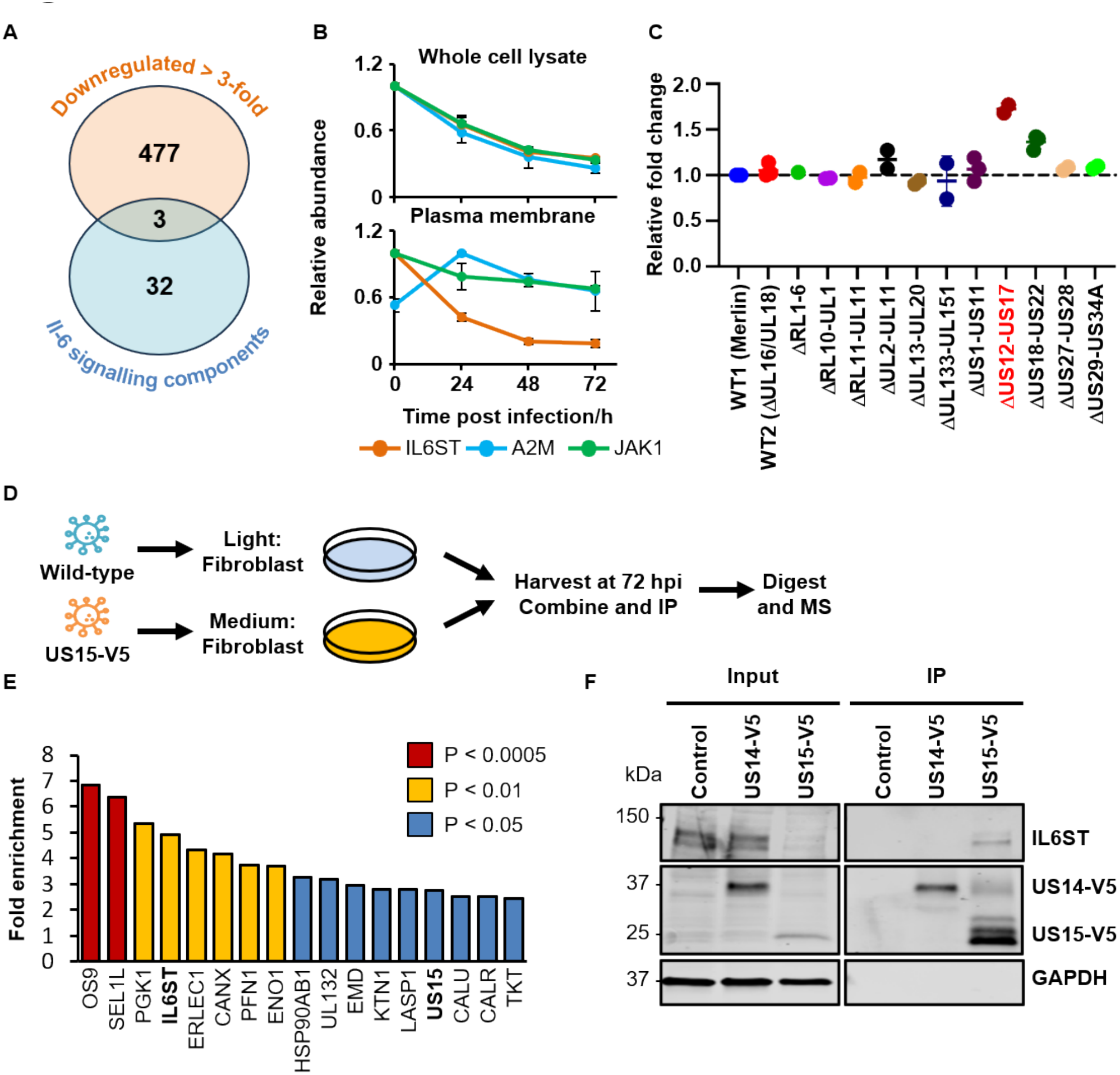
IL6ST is downregulated during HCMV infection and interacts with HCMV US15. (A) Venn diagram showing the overlap between 480 human proteins we previously identified to be downregulated during HCMV infection with a database of 45 proteins that have roles in the IL-6 signalling pathway, from [25]. To filter our previous data, we included proteins downregulated >3-fold and quantified in 3/3 whole cell experiments (WCL1, WCL2, WCL3 [6, 24]) by >1 peptide or at least 1/2 PM experiments (PM1, PM2 [6]). Of 45 proteins with roles in the IL-6 signalling pathway, 35 were quantified in this proteomic data. (B) Of the three proteins identified in the overlap in (A), IL6ST was the only protein downregulated early during infection in both WCL and PM experiments (data from Weekes *et al*, 2014 and Nightingale et al, 2022 [6, 24]). (C) The US12-US17 gene block is required for downregulation of IL6ST. Results from a proteomic screen of viral block deletion mutants (data from Nightingale *et al*., 2018 and 2022 [7, 24]), analysed in duplicate or triplicate across three independent experiments (MOI = 10, 72 hpi). Fold change was calculated relative to strain Merlin wild-type (WT1). A second control (WT2), a WT1 strain lacking UL16 and UL18, was also included [7]. (D) Schematic of SILAC co-IP. Samples were collected at 72 hpi from HFFF-TERTs infected with an HCMV recombinant expressing US15-V5 or WT virus. (E) Results of SILAC co-IP: US15 interacts with IL6ST. The fold enrichment of each protein was calculated as the ratio of medium-labelled (US15-V5) to light-labelled (WT) protein abundance in the V5 eluate. p values were estimated using significance A values, then corrected for multiple hypothesis testing [27]. Proteins enriched with p < 0.05 and quantified by least three detected peptides are shown. (F) Co-IP confirming that US15 downregulates and interacts with endogenous IL6ST. Full quantitative data underlying this figure are shown in S1 Table.

To identify the viral gene(s) responsible for IL6ST downregulation, we analysed data from our prior systematic proteomic screen using a panel of HCMV mutants, each deleted for one or other blocks of genes non-essential for replication in vitro [7, 24]. This analysis mapped IL6ST regulation primarily to the US12-US17 gene block, with a potential contribution from the US18-22 block (Fig 1C).

Our previous interactome data identified US15 as a high-confidence interactor of IL6ST [26]. To validate this interaction, we performed SILAC co-IP during infection with a US15-V5 HCMV recombinant compared to wild-type (WT) virus (Fig 1D). IL6ST was one of the most strongly enriched host proteins (Fig 1E). We confirmed the US15-IL6ST interaction by co-immunoprecipitation (co-IP) in HFFF-TERT cells stably expressing US15-V5 (Fig 1F). Notably, in the input, endogenous IL6ST protein was reduced in US15-V5-expressing cells compared with both vector control and cells expressing US14-V5, another member of the viral US12-21 family that served as a family-matched negative control.

### US15 is necessary and sufficient for rapid IL6ST downregulation

To determine whether US15 is necessary for IL6ST downregulation, we performed quantitative proteomic analysis of HFFF-TERTs infected with ΔUS15 or WT Merlin-strain HCMV. IL6ST was significantly upregulated in ΔUS15-infected cells compared with WT (Fig 2A, S2 Table). Proteomic quantitation of IL6ST and US15 over a 72 h time course showed that IL6ST downregulation correlated with increasing US15 expression, with IL6ST declining from 24 hpi (Fig 2B). We confirmed the temporal kinetics of IL6ST expression during infection by immunoblot (Fig 2C).

**Fig 2:**
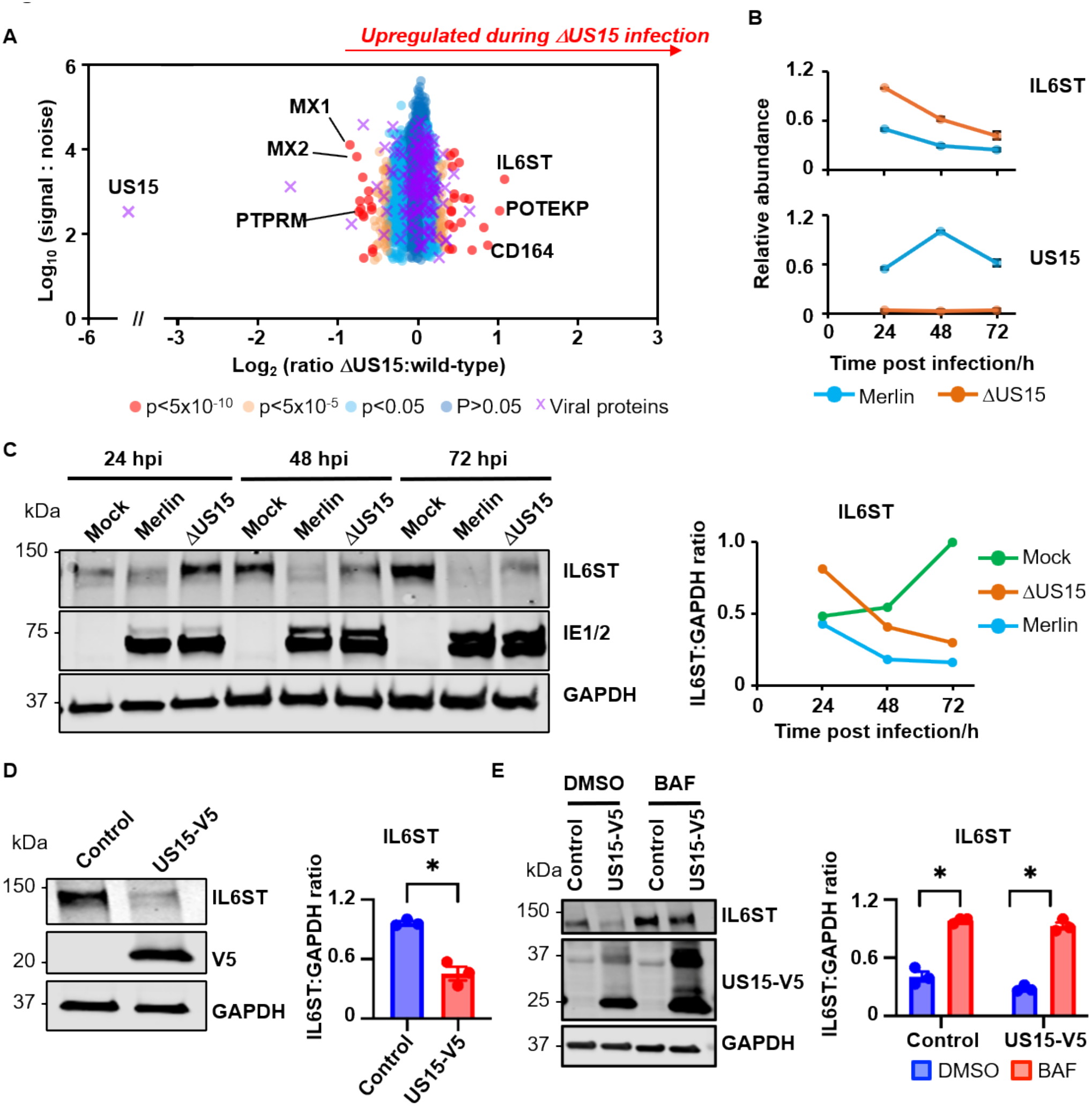
US15 is necessary and sufficient for rapid IL6ST downregulation. (A) Scatterplot of proteins measured during infection with WT or ΔUS15 HCMV demonstrated that US15 is necessary for IL6ST downregulation. The scatterplot shows 8,311 proteins quantified in at least one of two replicate experiments (48 hpi, MOI = 5). Fold change ratios and signal-to-noise values were averaged for proteins quantified in >1 experiment. Benjamini-Hochberg-adjusted significance A values were used to estimate p values (see Methods). Full data: S2 Table, which includes an interactive ‘plotter’ to visualise expression of any quantified human or viral protein. (B) Proteomic quantitation of the relative abundance of IL6ST and US15 over the time course of HCMV infection (HFFF-TERTs, n=2, MOI = 5, strain Merlin). IL6ST downregulation correlated with increasing US15 expression. (C) US15 is necessary for IL6ST downregulation. Immunoblot of HFFF-TERT cells infected with WT or ΔUS15 HCMV (MOI = 5). Right panel: quantification of IL6ST:GAPDH ratios. (D) US15 is sufficient for IL6ST downregulation. Immunoblot of HFFF-TERT cells stably expressing US15-V5 compared with vector control cells. Right panel: quantification of IL6ST:GAPDH ratios. Values shown are mean ± SEM (n = 3). p values were estimated using a paired, two-tailed t-test. *p < 0.05. (E) IL6ST degradation is inhibited by lysosomal inhibition. Cells expressing US15 or control were treated with Bafilomycin A1 (50 nM for 12 h) or vehicle (DMSO). Right panel: quantification of IL6ST:GAPDH ratios. Error bars show SEM (n=3). p values were estimated using paired t tests. *p < 0.05. Full quantitative data underlying Figures 2C-2E are shown in S1 Table.

To test whether US15 is sufficient for IL6ST downregulation, we examined IL6ST protein levels in HFFF-TERTs stably expressing US15-V5. Endogenous IL6ST was significantly reduced compared with vector control cells, consistent with the changes in input samples in the US15 co-IP (Figs 1F and 2D).

HCMV US12 family members including US18 and US20 redirect cell-surface immune receptors through endo-lysosomal pathways [28]. To investigate whether US15-mediated IL6ST downregulation also involves lysosomal degradation, we treated US15-V5-expressing HFFF-TERTs with bafilomycin A1 (BafA1), an inhibitor of the vacuolar H+-ATPase. BafA1 treatment rescued IL6ST in addition to US15 (Fig 2E), consistent with US15 being co-degraded alongside its substrate in the lysosome, a phenomenon previously reported for other US12 family members [7].

### US15 inhibits IL-6 trans-signalling

IL6ST is the shared signal-transducing receptor subunit for most IL-6 family cytokines and is essential for IL-6 trans-signalling via the JAK-STAT pathway. To determine whether US15-mediated IL6ST downregulation functionally impairs IL-6 signalling, we examined STAT1 and STAT3 phosphorylation in HFFF-TERTs stably expressing US15-V5 following stimulation with IL-6 and soluble IL-6Rα. Phosphorylation of STAT1 was significantly inhibited in US15-V5-expressing cells. STAT3 phosphorylation was reduced, but not to a level that was significant (Fig 3A).

**Fig 3.**
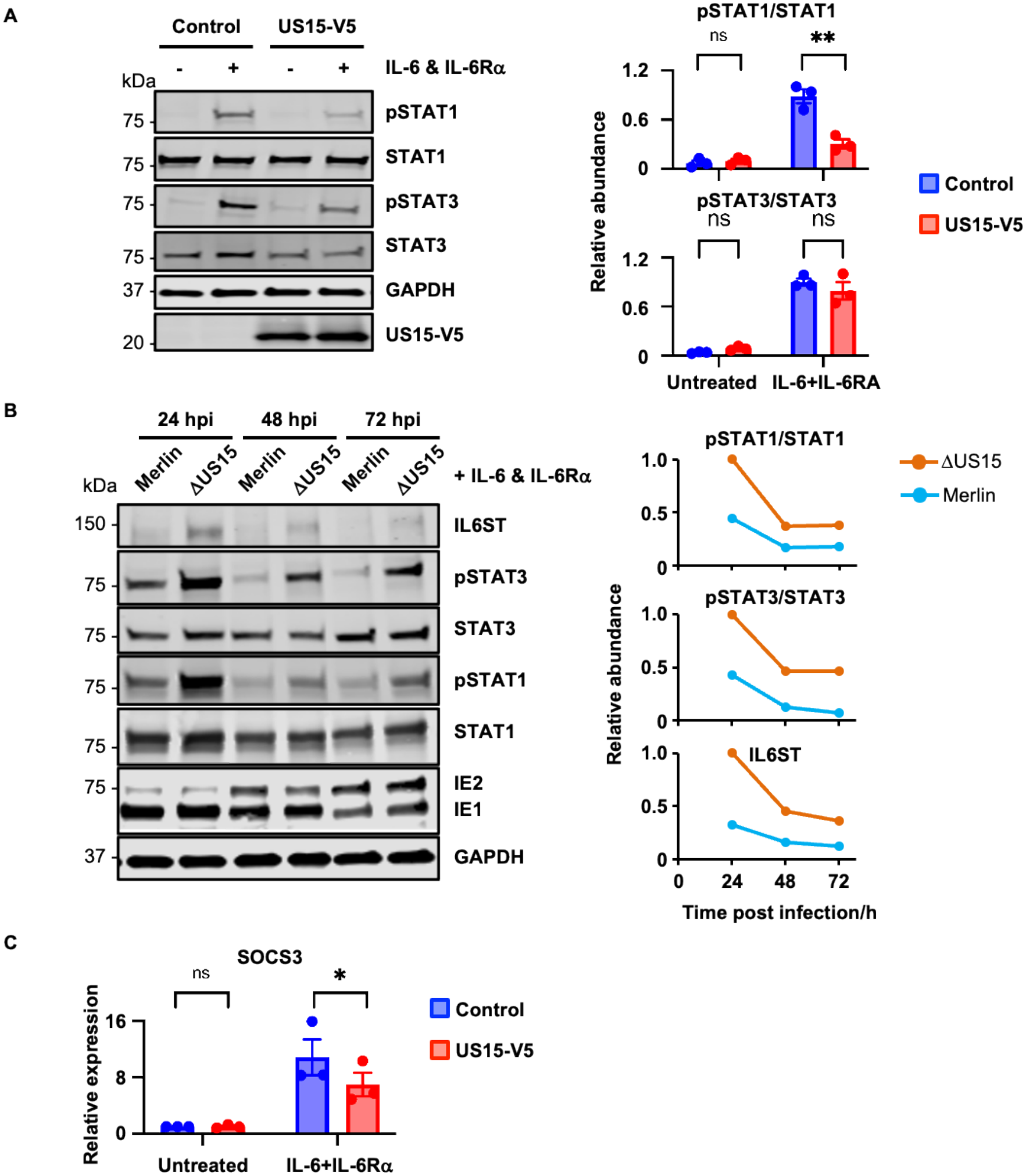
US15 inhibits IL-6 signalling. (A) Immunoblot showing that US15 is sufficient to inhibit STAT1 phosphorylation following IL-6 trans signalling. HFFF-TERTs stably expressing US15-V5 or control were stimulated for 30 min with IL-6 and soluble IL-6Rα applied at a 1:2 ratio. Right panel: quantification of pSTAT1:STAT1 and pSTAT3:STAT3 ratios. Values shown are mean ± SEM (n = 3). p values were estimated using two-way ANOVA. *p < 0.05, **p < 0.01; ns, not significant (p > 0.05). STAT3 phosphorylation was reduced in US15 expressing cells, but not to a level achieving significance. (B) Immunoblot showing that US15 is necessary to inhibit STAT1 and STAT3 phosphorylation following IL-6 trans signalling. HFFF-TERT cells were infected with WT or ΔUS15 HCMV (MOI = 5), then stimulated after 24, 48, 72 h of infection with IL-6 and soluble IL-6Rα at a 1:2 ratio. Right panel: quantification of pSTAT1:STAT1 and pSTAT3:STAT3 ratios. (C) SOCS3 mRNA expression was significantly reduced by US15 following IL-6 trans signalling. HFFF-TERTs stably expressing US15-V5 or control were stimulated for 30 min with IL-6 and soluble IL-6Rα at a 1:2 ratio, and SOCS3 mRNA measured by qRT-PCR. Values shown are mean ± SEM (n = 3). p values were estimated using two-way ANOVA. *p < 0.05; ns, not significant (p > 0.05). Full quantitative data underlying this figure are shown in S1 Table.

To confirm these findings in the context of viral infection, we compared STAT1 and STAT3 phosphorylation in ΔUS15- and WT-infected HFFF-TERTs following IL-6 trans-signalling stimulation at 24, 48 and 72 hpi. Phosphorylation of both STAT1 and STAT3 was rescued in ΔUS15-infected cells compared with WT (Fig 3B), consistent with restored IL6ST expression enabling downstream signalling.

To assess the consequences of US15-mediated IL-6 signalling impairment, we measured expression of the IL-6 transcriptional target SOCS3 by qRT-PCR. SOCS3 mRNA was significantly reduced in US15-V5-expressing cells following IL-6 trans-signalling (Fig 3C). Together, these results demonstrate that US15-mediated IL6ST downregulation functionally impairs IL-6 trans-signalling, with inhibition of STAT1/3 phosphorylation and a consequent reduction in the expression of downstream transcriptional targets.

## Discussion

In this study, we identify HCMV protein US15 as a regulator of the shared IL-6-family receptor subunit IL6ST. Cross-referencing 480 proteins downregulated during HCMV infection with a database of IL-6 signalling components identified only three overlapping proteins, of which IL6ST is the central signal-transducing co-receptor required for all IL-6-family cytokine signalling [20]. Of the remaining two overlapping proteins, HCMV-mediated degradation of JAK1 and the associated disruption of JAK–STAT signalling has already been mechanistically characterised [29]. A2M is an IL-6-inducible acute-phase protein and downstream transcriptional output of IL-6 signalling [30, 31]. Its downregulation during infection may therefore reflect the combined effect of virally-induced degradation of IL6ST and JAK1.

HCMV’s inhibition of IL-6 signalling further downstream of JAK1 involves the association of HCMV IE1 with STAT3. This both promotes STAT3 nuclear accumulation and disrupts IL-6-induced STAT3 phosphorylation, reducing SOCS3 expression [22]. IE1 can also redirect IL-6 signalling towards a STAT1-dominated, IFNγ-like transcriptional programme [23]. US15 therefore acts at a mechanistically distinct level by reducing the abundance of the receptors required to initiate signalling, whereas IE1 acts downstream to alter the resulting STAT response. These mechanisms may therefore act in a complementary fashion, and the later kinetics of expression of US15 compared to IE1 may provide IL-6 signalling inhibition at a different stage of viral infection. The existence of multiple HCMV proteins that regulate the IL6ST-JAK-STAT axis suggests that precise control of this pathway provides an advantage during infection, rather than demonstrating IL-6 signalling as uniformly antiviral or proviral.

Since IL6ST is a common signal-transducing receptor subunit for multiple IL-6-family cytokines, the consequences of US15 expression may extend beyond IL-6 trans-signalling. Potentially affected pathways include responses to oncostatin M (OSM), leukaemia inhibitory factor (LIF) and IL-11, although these cytokines use distinct receptor complexes and may differ in their sensitivity to partial IL6ST depletion [20]. Only IL-6 trans-signalling was tested here, and it therefore remains to be determined whether US15 broadly suppresses IL6ST-family cytokine responses or preferentially affects particular ligands, cell types or signalling outputs.

Bafilomycin A1 restored IL6ST abundance in US15-expressing cells, supporting a mechanism dependent on vacuolar acidification and endo-lysosomal degradation. Bafilomycin A1 also increased US15 abundance, indicating that US15 itself undergoes acidification-sensitive turnover. It remains to be established whether US15 acts on newly synthesised IL6ST within the secretory pathway, alters receptor recycling, accelerates endocytosis from the plasma membrane, or diverts IL6ST from an endosomal compartment. This is interesting because IL6ST is itself subject to regulated endocytosis and lysosomal turnover. Following IL-6 stimulation, IL6ST can be ubiquitinated through a SHP2- and c-Cbl-dependent mechanism, recognised by the endosomal sorting protein Hrs and delivered to lysosomes, thereby limiting the duration of signalling [32]. Recent work has also shown that IL-6 regulates the balance between IL6ST recycling and lysosomal degradation [33]. These observations raise the possibility that US15 exploits or accelerates an endogenous IL6ST turnover rather than creating an entirely distinct degradative route.

The acidification-dependent pathway implicated here also illustrates the diversity of degradative mechanisms used by HCMV to remodel the host cell surface. For example, in contrast to US15, the HCMV US2 protein recruits components of the endoplasmic-reticulum-associated degradation (ERAD) pathway, including the E3 ligase TRC8, to promote dislocation and proteasomal destruction of newly synthesised MHC class I molecules [34]. HCMV therefore targets membrane and secretory-pathway proteins at multiple intracellular stages, using both proteasomal and lysosomal systems to limit their accumulation at the cell surface.

The US12-21 family, of which US15 is a member, comprises ten sequentially arranged genes, with homologues present in higher-primate cytomegaloviruses. Phylogenetic analyses suggest that the family arose through ancient gene duplication and divergence of an ancestral gene in response to selective pressure [35]. Several members have been assigned immune evasion functions. The best-characterised is the independent and cooperative targeting of the NKG2D ligand MICA for lysosomal degradation by US18 and US20, leading to reduced NK cell degranulation in response to HCMV-infected cells [28]. US18 and US20 also reduce surface expression of the NKp30 ligand B7-H6 through a mechanism involving endosomal and lysosomal degradation [36, 37]. Broader proteomic analysis has implicated other US12-21 family members in the regulation of plasma membrane receptors [36].

Although our findings establish US15 as a major determinant of IL6ST downregulation, they also suggest that other viral proteins may contribute. Deletion of the US18–US22 gene block partially restored IL6ST abundance (Fig 1C), while IL6ST continued to decline during infection with ΔUS15 HCMV, albeit to a lesser extent than during wild-type infection (Fig 2B). These observations are consistent with the cooperative regulation of host proteins by multiple US12-family members that we have described previously [36], although they do not establish whether these proteins act together or through independent mechanisms. US15-mediated IL6ST downregulation therefore extends an emerging theme within the US12-21 family, whereby gene duplication and divergence generated viral factors that regulate distinct, but sometimes overlapping, classes of host cell surface proteins. Such functional overlap may enable more efficient or sustained modulation of host immune receptors during infection.

Several limitations of this study should be noted. The intracellular compartment in which US15 and IL6ST first associate remains unknown. Bafilomycin rescue supports an acidification-dependent degradative mechanism but does not visualise receptor delivery to lysosomes or distinguish altered biosynthetic trafficking from enhanced endocytosis or reduced recycling. The proposed co-degradation of US15 and IL6ST also remains a model rather than a demonstrated process. Finally, the effects of US15 on signalling by other IL-6-family cytokines, viral replication, immune-cell recognition and infection in other physiologically relevant cell types remain to be established.

In summary, this study identifies US15 as a novel viral factor regulating IL6ST downregulation. US15 associates with IL6ST, is required for its efficient downregulation during HCMV infection and is sufficient to reduce endogenous receptor abundance. Pharmacological evidence supports degradation through a lysosomal pathway, while functional experiments demonstrate attenuation of IL-6 trans-signalling. These findings assign a molecular function to US15, provide a directly validated cytokine-receptor target for the US12-21 family and identify receptor-level regulation of IL6ST-dependent cytokine signalling as a novel mechanism of HCMV immune modulation.

## Materials and Methods

### Cells and cell culture

Human fetal foreskin fibroblast cells immortalised with human telomerase (HFFF-TERTs, male) [38] were grown in Dulbecco’s modified Eagle’s medium (DMEM) supplemented with foetal bovine serum (FBS; 10% v/v, Sigma) at 37°C in 5% v/v CO_2_. HFFF-TERTs have been tested at regular intervals since isolation to confirm that human leukocyte antigen (HLA) and MHC Class I Polypeptide-Related Sequence A (MICA) genotypes, cell morphology and antibiotic resistance are unchanged. In addition, HCMV strain Merlin only grows in human fibroblast cells (dermal or foreskin in origin), further reducing the possibility that they have been contaminated with another cell type. HEK293T cells (female) (a gift from Professor Paul Lehner) were grown in DMEM supplemented with FBS (10% v/v) and were used only for lentiviral packaging. All cells were confirmed to be mycoplasma-negative (Lonza MycoAlert).

### Viruses

The genome sequence of HCMV strain Merlin (GenBank accession AY446894) is designated the reference HCMV sequence (RefSeq accession NC_006273.2) by the National Center for Biotechnology Information, and was originally sequenced after three passages in human fibroblast cells [3, 39]. A recombinant version (RCMV1111) of this strain was derived by transfection of a sequenced BAC clone [39]. RCMV1111 contains point mutations in two genes (RL13 and UL128) that enhance stability in fibroblasts [39]. HCMV expressing rGFP from a P2A self-cleaving peptide at the 3’-end of the UL36 coding region (RCMV2582) was generated by recombineering the strain Merlin BAC as described previously [39]. The single gene deletion mutant ΔUS15 (RCMV1800) generated on a background of RCMV1111 was used for functional experiments wheras ΔUS15 (RCMV3731) and US15-V5 (3734) generated on a background of RCMV2582 was used in proteomics. Viral stocks were prepared in HFFF-TERTs as described previously [40]. Viruses were titrated by plating 1.5 × 10^5^ cells in 12-well plates. After 24 h, cells were infected with viral stocks diluted at 1:16, 1:64, 1:256, 1:1024 in DMEM for 2 h prior to replacement with DMEM + 10% FBS. Cells were harvested for flow cytometry at 24 h infection, and the viral titre estimated from the percentage of GFP-positive cells. Whole-genome consensus sequences of passage 1 of all recombinant viruses were determined using the Illumina platform as described previously [41].

### Viral infections

For HCMV infection, the required volume of viral stock to achieve the multiplicity of infection (MOI) described in the results section was diluted in serum-free DMEM, mixed gently and applied to HFFF-TERTs. Mock infections were performed identically but with DMEM instead of viral stock. Time zero was considered the time at which cells first came into contact with virus. Cells were incubated with virus for 2 h at 37°C on a rocking platform, and the medium was replaced with DMEM + FBS.

### Plasmid construction

US15 was amplified from Merlin-strain HCMV US15 that had previously been cloned into a RAd vector [42]. Primers were designed to recognise the 3’ end of the HCMV major immediate early promoter (MIEP; forward) and the 3’ end of the gene (reverse) [26]. Both primers had flanking Gateway attB sequences for the purpose of cloning, and V5 and additional linker sequences were incorporated as required. PCR employed PfuUltra II Fusion HS DNA polymerase (Agilent). Constructs were subsequently cloned into lentiviral destination vector pHAGE-pSFFV using the Gateway system (Thermo Scientific). US14-V5 was cloned similarly and served as a family-matched negative control.

### Stable cell line production

Lentiviral particles were generated through transfection of HEK293T cells with the lentiviral transfer vector plus four helper plasmids (VSVG, TAT1B, MGPM2, CMV-Rev1B), using TransIT-293 transfection reagent (Mirus) according to the manufacturer’s recommendations [7]. Viral supernatant was typically harvested 48 h after transfection, cell debris was removed with a 0.22 μm filter, and target cells were transduced for 48 h then subjected to antibiotic selection for two weeks.

### Proteomic analyses

#### SILAC-based co-immunoprecipitation

For SILAC co-IP during viral infection, HFFF-TERTs were grown in SILAC DMEM (Thermo Fisher) lacking arginine and lysine, supplemented with 10% dialysed FBS, penicillin/streptomycin, 280 mg/l L-proline and either light (Arg 0, Lys 0) or medium (Arg 6, Lys 4) amino acids at 50 mg/l for at least seven cell divisions to achieve full incorporation. Medium-labelled HFFF-TERTs were infected with US15-V5-tagged HCMV and light-labelled HFFF-TERTs with WT virus at MOI 5. Samples were collected at 72 hpi. Cells were harvested in lysis buffer (1% w/v digitonin (Merck Milli-pore) in TBS (Sigma) and Roche protease inhibitor cocktail), tumbled for 15 min at 4°C and then centrifuged at 16,100 g for 15 min at 4°C. The supernatants were then clarified by filtration through a 0.7 μm filter and incubated for 3 h with immobilised mouse monoclonal anti-V5 agarose resin. Samples were washed once with lysis buffer, twice with 0.2% (w/v) digitonin in TBS and then once with TBS. Subsequently, proteins bound to the anti-V5 resin were eluted twice by adding 200 ml of 250 mg/ml V5 peptide (Alpha Diagnostic International) in PBS at 37°C for 30 min with agitation. Finally, proteins were precipitated with 20% trichloroacetic acid (TCA), washed once with 10% TCA, washed three times with cold acetone and dried to completion using a centrifugal evaporator. Samples were resuspended in digestion buffer (50 mM Tris-HCl pH 8.5, 10% acetonitrile (AcN), 1 mM DTT, 10 ug/ml Trypsin) and incubated overnight at 37°C with agitation. The reaction was quenched with 50% formic acid (FA), subjected to C18 solid-phase extraction, and vacuum-centrifuged to complete dryness. Samples were reconstituted in 4% acetonitrile/5% formic acid and divided into technical duplicates prior to LC-MS/MS on an Orbitrap Lumos. For validation of the US15-IL6ST interaction, co-IP was performed in HFFF-TERTs stably expressing US15-V5, US14-V5 or vector control. Cells were harvested and processed as above.

#### Whole cell lysate protein digestion

Cells were washed twice with phosphate buffered saline (PBS), and 250 µl lysis buffer added (6M Guanidine/50 mM HEPES pH 8.5). Cell lifters (Corning) were used to scrape cells in lysis buffer, which was removed to an eppendorf tube, vortexed extensively then sonicated. Cell debris was removed by centrifuging at 21,000 g for 10 min twice. Dithiothreitol (DTT) was added to half of the sample to a final concentration of 5mM and incubated at room temperature for 20 mins. Cysteines were alkylated with 15 mM iodoacetamide and incubated for 20 min at room temperature in the dark. Excess iodoacetamide was quenched with DTT for 15 mins. Samples were diluted with 200 mM HEPES pH 8.5 to 1.5 M Guanidine followed by digestion at room temperature for 3 h with LysC protease at a 1:100 protease-to-protein ratio. Samples were further diluted with 200mM HEPES pH8.5 to 0.5 M Guanidine. Trypsin was then added at a 1:100 protease-to-protein ratio followed by overnight incubation at 37°C. The reaction was quenched with 5% formic acid and centrifuged at 21,000 g for 10 min to remove undigested protein. Peptides were subjected to C18 solid-phase extraction (SPE, Sep-Pak, Waters) and vacuum-centrifuged to near-dryness.

#### Peptide labelling with tandem mass tags (TMT)

In preparation for TMT labelling, desalted peptides were dissolved in 200mM HEPES pH8.5. Peptide concentration was measured by microBCA (Pierce), and 25 μg of peptide labelled with TMT reagent. TMT reagents (0.8 mg) were dissolved in 43 µl anhydrous acetonitrile and 3 µl added to peptide at a final acetonitrile concentration of 30% (v/v). Following incubation at room temperature for 1 h, the reaction was quenched with hydroxylamine to a final concentration of 0.3% (v/v). TMT-labelled samples were combined at a 1:1:1:1:1:1:1:1:1:1:1:1:1:1:1:1:1:1 ratio. The sample was vacuum-centrifuged to near dryness and subjected to C18 SPE (Sep-Pak, Waters). An unfractionated single-shot was analysed initially to ensure similar peptide loading across each TMT channel, thus avoiding the need for excessive electronic normalization. As all normalisation factors were >0.5 and <2, data for each single-shot experiment was analysed with data for the corresponding fractions to increase the overall number of peptides quantified. Normalisation is discussed in ‘Data Analysis’ and high pH reversed-phase (HpRP) fractionation is discussed below.

#### Offline HpRP Fractionation

TMT-labelled tryptic peptides were subjected to HpRP fractionation using an Ultimate 3000 RSLC UHPLC system (Thermo Fisher Scientific) equipped with a 2.1 mm internal diameter (ID) x 25 cm long, 1.7 µm particle Kinetix Evo C18 column (Phenomenex). Mobile phase consisted of A: 3% acetonitrile (MeCN), B: MeCN and C: 200 mM ammonium formate pH 10. Isocratic conditions were 90% A/10% C, and C was maintained at 10% throughout the gradient elution. Separations were conducted at 45 °C. Samples were loaded at 200 µl/minute for 5 minutes. The flow rate was then increased to 400 µl/minute over 5 minutes, after which the gradient elution proceed as follows: 0-19% B over 10 minutes, 19-34% B over 14.25 minutes, 34-50% B over 8.75 minutes, followed by a 10 minutes wash at 90% B. UV absorbance was monitored at 280 nm and 15 s fractions were collected into 96 well microplates using the integrated fraction collector. Fractions were recombined orthogonally in a checkerboard fashion, combining alternate wells from each column of the plate into a single fraction, and commencing combination of adjacent fractions in alternating rows. Wells were excluded prior to the start or after the cessation of elution of peptide-rich fractions, as identified from the UV trace. This yielded two sets of 12 combined fractions, A and B, which were dried in a vacuum centrifuge and resuspended in 10 µl MS solvent (4% MeCN/5% formic acid) prior to LC-MS3. 12 set ‘A’ fractions were used for MS analysis.

#### LC-MS3

MS data were generated using an Orbitrap Fusion Lumos (Thermo). An Ultimate 3000 RSLC UHPLC machine equipped with a 300 µm internal diameter × 5 mm Acclaim PepMap µ-Precolumn (Thermo) and a 75 µm internal dimeter × 50 cm 2.1 µm particle Acclaim PepMap RSLC analytical column were used. The loading solvent was 0.1% FA. The analytical solvent consisted of 0.1% FA (A) and 80% AcN + 0.1% FA (B). All separations were carried out at 40 °C. Samples were loaded at 5 µl/min for 5 min in loading solvent. The analytical gradient consisted of 3-7% B over 3 min, 7-37% B over 173 min, followed by a 4 min wash at 95% B and equilibration at 3% B for 15 min. Each analysis used a MultiNotch MS3-based TMT method. The following settings were used: MS1: 380-1500 Th, 120,000 resolution, 2×10^5^ automatic gain control (AGC) target, 50 ms maximum injection time. MS2: Quadrupole isolation at an isolation width of mass-to-charge ratio (m/z) 0.7, collision-induced dissociation fragmentation (normalised collision energy (NCE) 34) with ion trap scanning in turbo mode from m/z 120, 1.5×10^4^ AGC target, 120 ms maximum injection time. MS3: In Synchronous Precursor Selection mode, the top 10 MS2 ions were selected for higher energy collision dissociation (HCD) fragmentation (NCE 45) and scanned in the Orbitrap at 60,000 resolution with an AGC target of 1×10^5^ and a maximum accumulation time of 150 ms. Ions were not accumulated for all parallelisable time. The entire MS/MS/MS cycle had a target time of 3 s. Dynamic exclusion was set to ± 10 ppm for 70 s. MS2 fragmentation was trigged on precursors 5×10^3^ counts and above.

#### Immunoblotting

HFFF-TERTs were used for all experiments. For most immunoblots, cells were washed with ice-cold PBS and lysed for 30 min on ice with either a Nonidet P-40 (NP-40) based lysis buffer (50 mM Tris-HCl pH 8.0, 150 mM NaCl, 1 mM EDTA, 10% (v/v) glycerol, 1% (v/v) Triton X-100 and 0.05% (v/v) NP-40) or a digitonin buffer (1 % w/v digitonin in TBS) containing Complete Protease Inhibitor Cocktail (Roche). Lysates were reduced with 6X Protein Loading Dye (Tris 375 mM pH 6.8, 12% SDS, 30% glycerol, 0.6 M DTT, 0.06% bromophenol blue) for 10 min at 60 °C. Protein samples were then separated by polyacrylamide gel electrophoresis (PAGE) using 4-15% TGX Precast Protein Gels (Bio-rad) then transferred to 0.2 µm nitrocellulose membranes using Trans-Blot Systems (Bio-rad). The following primary antibodies were used: anti-IL6ST (1:1000, #3732, Cell Signalling), anti-phospho-STAT1 (Tyr701) (1:1000, #9167, Cell Signalling), anti-STAT1 (1:1000, #9172, Cell Signalling), anti-phospho-STAT3 (Tyr705) (1:1000, #9145, Cell Signalling), anti-STAT3 (1:1000, #9139, Cell Signalling), anti-HCMV IE1/2 (1:100, #AB53495, Abcam), anti-glyceraldehyde 3-phosphate dehydrogenase (GAPDH) (1:10,000, #MAB5718, R&D Systems), anti-V5 (1:1000, #13202, Cell Signaling). Secondary antibodies were: IRDye 680RD goat anti-mouse (925-68070, LI-COR), IRDye 800CW goat anti-rabbit (925-32211, LI-COR). Fluorescent signals were detected using a LI-COR Odyssey and images were processed using Image Studio Lite (LI-COR).

#### IL-6 trans-signalling stimulation

For IL-6 trans-signalling stimulation, HFFF-TERTs stably expressing US15-V5 or vector control, or HFFF-TERTs infected with WT or ΔUS15 HCMV, were stimulated with recombinant human IL-6 (#570804, BioLegend) at 12 ng/mL and soluble IL-6Rα (#751504, Biolegend) at 24 ng/mL (1:2 ratio) for 30 min. For the time course experiment (Fig 3B), infected cells were stimulated at 24, 48 and 72 hpi. Following stimulation, cells were washed with ice-cold PBS and lysed for immunoblotting as described above.

#### Bafilomycin A1 treatment

To assess the role of lysosomal degradation, HFFF-TERTs stably expressing US15-V5 or vector control were treated with bafilomycin A1 (BafA1; #BML-CM110-0100, Enzo) at 50 nM or vehicle (DMSO; # D8418, Sigma-Aldrich) for 12 h prior to harvest. Cells were then washed with ice-cold PBS and lysed for immunoblotting as described above.

#### RT-qPCR

Total RNA from HFFF-TERTs stably expressing US15-V5 or vector control, with or without IL-6 trans-signalling stimulation, was extracted using RNeasy Mini Kit ( #74104, Qiagen). cDNA was synthesised using GoScript Reverse Transcriptase (#A5001, Promega), followed by RT-qPCR using TaqMan Universal PCR Master Mix (#4304437, Thermo Fisher Scientific) and 20× TaqMan Gene Expression Assays (FAM-MGB dye; Thermo Fisher Scientific) on 7500 Fast & 7500 Real-Time PCR Systems (Applied Biosystems). TaqMan assay IDs for SOCS3 and GAPDH (as an internal control) are Hs02330328_s1 and Hs02786624_g1. The PCR program started with activation at 95°C for 10 min, followed by 40 cycles of denaturation at 95°C for 15 s and annealing/extension at 60°C for 1 min.

### Quantification and Statistical Analysis

#### Data analysis

Mass spectra were processed using a Sequest-based software pipeline for quantitative proteomics, ‘‘MassPike’’, through a collaborative arrangement with Professor Steven Gygi’s laboratory at Harvard Medical School. MS spectra were converted to mzXML using an extractor built upon Thermo Fisher’s RAW File Reader library (version 4.0.26). In this extractor, the standard mzxml format has been augmented with additional custom fields that are specific to ion trap and Orbitrap mass spectrometry and essential for TMT quantitation. These additional fields include ion injection times for each scan, Fourier Transform-derived baseline and noise values calculated for every Orbitrap scan, isolation widths for each scan type, scan event numbers, and elapsed scan times. This software is a component of the MassPike software platform and is licensed by Harvard Medical School.

A combined database was constructed from (a) the human Uniprot database (26th January, 2017), (b) the HCMV strain Merlin Uniprot database, (c) all additional non-canonical human cytomegalovirus ORFs described by Stern-Ginossar *et al*. [43], (d) a six-frame translation of HCMV strain Merlin filtered to include all potential ORFs of ≥8 amino acids (delimited by stop-stop rather than requiring ATG-stop) and (e) common contaminants such as porcine trypsin and endoproteinase LysC. ORFs from the six-frame translation (6FT-ORFs) were named as follows: 6FT_Frame_ORFnumber_length, where Frame is numbered 1-6, and length is the length in amino acids. The combined database was concatenated with a reverse database composed of all protein sequences in reversed order. Searches were performed using a 20 ppm precursor ion tolerance. Fragment ion tolerance was set to 1.0 Th. TMT tags on lysine residues and peptide N termini (Experiment 1: 229.162932 Da; Experiments 2-3: 304.2071 Da) and carbamidomethylation of cysteine residues (57.02146 Da) were set as static modifications, while oxidation of methionine residues (15.99492 Da) was set as a variable modification.

To control the fraction of erroneous protein identifications, a target-decoy strategy was employed [44]. Peptide spectral matches (PSMs) were filtered to an initial peptide-level false discovery rate (FDR) of 1% with subsequent filtering to attain a final protein-level FDR of 1%. PSM filtering was performed using a linear discriminant analysis, as described previously [44]. This distinguishes correct from incorrect peptide IDs in a manner analogous to the widely used Percolator algorithm (https://noble.gs.washington.edu/proj/percolator/), though employing a distinct machine-learning algorithm. The following parameters were considered: XCorr, ΔCn, missed cleavages, peptide length, charge state, and precursor mass accuracy.

Protein assembly was guided by principles of parsimony to produce the smallest set of proteins necessary to account for all observed peptides (algorithm described in [44]). Where all PSMs from a given HCMV protein could be explained either by a canonical gene or non-canonical ORF, the canonical gene was picked in preference. In a small number of cases, PSMs assigned to a non-canonical or 6FT-ORF were a mixture of peptides from the canonical protein and the ORF. This most commonly occurred where the ORF was a 5’-terminal extension of the canonical protein (thus meaning that the smallest set of proteins necessary to account for all observed peptides included the ORFs alone). In these cases, the peptides corresponding to the canonical protein were separated from those unique to the ORF, generating two separate entries.

Proteins were quantified by summing TMT reporter ion counts across all matching peptide-spectral matches using “MassPike”, as described previously [45]. Briefly, a 0.003 Th window around the theoretical m/z of each reporter ion was scanned for ions and the maximum intensity nearest to the theoretical m/z was used. The primary determinant of quantitation quality is the number of TMT reporter ions detected in each MS3 spectrum, which is directly proportional to the signal-to-noise (S:N) ratio observed for each ion. An isolation specificity filter with a cut-off of 50% was additionally employed to minimise peptide co-isolation. Peptide-spectral matches with poor quality MS3 spectra (a combined S:N ratio of less than 250 across all TMT reporter ions) or no MS3 spectra at all were excluded from quantitation. Peptides meeting the stated criteria for reliable quantitation were then summed by parent protein, in effect weighting the contributions of individual peptides to the total protein signal based on their individual TMT reporter ion yields. Protein quantitation values were exported for further analysis in Excel.

For protein quantitation, reverse and contaminant proteins were removed, then each reporter ion channel was summed across all quantified proteins and normalised assuming equal protein loading across all channels. For further analysis and display in Figures, fractional TMT signals were used (i.e. reporting the fraction of maximal signal observed for each protein in each TMT channel, rather than the absolute normalized signal intensity). This effectively corrected for differences in the numbers of peptides observed per protein. For the TMT-based experiments, normalised S:N values are presented in S2 Table. As it was not possible confidently to assign peptides to only two HLA-A, -B or -C alleles, signal:noise values were further summed for each of these alleles to give a single combined result for each of HLA-A, -B or -C.

### Statistical analysis

For immunoblot quantification of IL6ST:GAPDH ratios in US15-V5-expressing cells compared with vector control (Fig 2D), p values were estimated using a paired, two-tailed t-test (n = 3). For BafA1 treatment experiments (Fig 2E), p values were estimated using a paired t-test (n = 3). For IL-6 trans-signalling experiments (Fig 3A), p values were estimated using two-way ANOVA (n = 3). For SOCS3 qRT-PCR (Fig 3C), p values were estimated using two-way ANOVA (n = 3). All statistical analyses were performed using GraphPad Prism (10.5.0). P values of <0.05 were considered significant. Most experiments were performed as biological replicates, with the exact sample sizes indicated in the figure legends.

## Supporting information

S1 Table: Quantitative data underlying each figure.

S2 Table: Quantitative proteomic analysis of HFFF-TERTs infected with wild-type or ΔUS15 HCMV over time, underlying Figs 2A-2B. The “Plotter” worksheet is interactive, enabling visualisation of the expression of any quantified human and viral protein.

## Data availability

The mass spectrometry proteomics data will be deposited to the ProteomeXchange Consortium (http://www.proteomexchange.org/) via the PRIDE partner repository [46]. All materials described in this manuscript, and any further details of protocols employed can be obtained on request from the corresponding author by email to.

## Acknowledgments

We are grateful to Prof. Steven Gygi for providing access to the “MassPike” software pipeline for quantitative proteomics. This research was supported by the CIMR Flow Cytometry, Microscopy and Proteomics Core Facilities.

## Author Contributions

Conceptualization: M.P.W. Investigation: X.W., M. O., B. R., C.A. F, R.A. Data analysis: X.W., M.P.W. Funding acquisition: M.P.W. Supervision: R.J.S., M.P.W. Writing: X.W., M.P.W. All authors edited the manuscript.

